# Smartphone-based Artificial Intelligence Tools for Identification of Medically Important Calyptrate Flies in Awka, Nigeria

**DOI:** 10.64898/2026.12.08.772305

**Authors:** Maduabuchi I. Aniekwe, Chukwuemeka C. Ofordile, Ifeanyi F. Omah, Emmanuel O. Ogbuefi

## Abstract

Calyptrate flies carry enteric pathogens and cause myiasis, but identifying them to species requires taxonomic expertise that is scarce in many African settings. Artificial intelligence tools that identify insects from smartphone photographs could help to close this gap, yet their performance on African flies is largely unknown. Hence, we compared how reliably iNaturalist (a specialised biodiversity platform) and Google Gemini (a general-purpose multimodal large language model) identify adult calyptrate flies collected in Awka, Nigeria. A total of 100 flies were identified to species level using standard morphological keys under a stereo-microscope at 40× magnification by consensus of two entomologists. These included *Lucilia cuprina* (65%), *Musca domestica* (27%), *Chrysomya megacephala* (6%) and *Sarcophaga africa* (2%). We photographed the flies with a smartphone and their images were evaluated across both platforms. iNaturalist identified more specimens to species than Gemini (24% versus 9%; *P* < 0.001), whereas Gemini identified more specimens to genus (70% versus 30%; *P* < 0.001). However, both rankings depended on a single blowfly, *Lucilia cuprina*, which made up 65% of the sample. Gemini had no genus-level advantage among the other species, and the species-level ranking would reverse if these specimens were the closely related *L. sericata*. Neither tool exceeded 30% overall accuracy at species level in any scenario tested, and Gemini’s self-reported confidence scores failed to reliably distinguish correct from incorrect identifications. Current smartphone-based AI platforms cannot replace expert morphological identification for routine public health surveillance of medically important calyptrate flies in Nigeria. Relying on unverified AI identifications risks misclassifying disease vectors and distorting local pathogen or myiasis risk assessments. While these tools may serve as preliminary screening aids to narrow candidate taxa, effective vector surveillance requires trained entomological verification and balanced, DNA-barcoded regional reference datasets before AI tools are deployed in public health workflows.

## Introduction

Calyptrate flies are a diverse group of Diptera that includes houseflies, blowflies, and flesh flies [1]. Many species live close to people and carry pathogens between waste, food, and households [2]. In Nigeria, the housefly *Musca domestica* carries *Salmonella* and *Shigella* species [3], antimicrobial-resistant bacteria [4, 5], and intestinal parasites [6, 7]. Blowflies of the genera *Lucilia* and *Chrysomya*, and flesh flies of the genus *Sarcophaga*, cause human myiasis across sub-Saharan Africa [8]. Calyptrate flies also threaten food security as pests of livestock and contaminants of food [9]. The same feeding habits make them useful for monitoring wildlife, because carrion flies carry the DNA of the animals on which they feed [10].

Species differ in the pathogens they carry and the diseases they cause, so surveillance and control depend on accurate identification [11]. Traditionally, taxonomists examine a specimen under a microscope and work through a dichotomous key, scoring characters such as bristle arrangement, wing venation, body colour, and, in some groups, dissected genitalia. This process is slow, requires intact adult specimens, and depends on a shrinking number of experts [12, 13].

DNA barcoding and metabarcoding resolve many of these problems, but they require laboratory infrastructure, technical expertise, and reagents that are often unavailable for routine use in resource-limited settings [14, 15]. Surveillance programmes therefore need methods that are faster than microscopy and cheaper than sequencing.

Artificial intelligence (AI) tools that identify insects from photographs are a candidate, because they need only a smartphone and an internet connection [16, 17]. Two types are now widely accessible. Specialised platforms such as iNaturalist use computer-vision models trained on millions of photographs of organisms drawn from around the world. General-purpose multimodal large language models such as Google Gemini interpret images alongside text instructions but are not built for taxonomy [18]. How well either type identifies Afrotropical flies remains largely unexplored. We tested whether these tools can identify medically important calyptrate flies from Nigeria, and to what taxonomic level. We submitted smartphone photographs of 100 flies from Awka to iNaturalist and Gemini AI platforms, and compared the results with expert morphological identification. Neither tool identified flies to species reliably, and which tool appeared better depended on whether the dominant blowfly was scored as *L. cuprina* or *L. sericata*. Our findings support the use of these tools as aids to expert identification, not as replacements for it.

This article was previously posted to the bioRxiv preprint server on December 11, 2026.

## Materials and Methods

### Ethics

The Department of Parasitology and Entomology, Nnamdi Azikiwe University, Awka, approved this study.

### Specimen collection

We collected adult flies with sweep nets from abattoirs, refuse dumpsites, and residential areas in Awka, Nigeria. We transferred the flies to clean glass containers, transported them to the laboratory, and euthanised them with ethyl acetate vapour [19].

### Reference identification

We included intact adult calyptrate flies and excluded specimens with visible damage, distortion, or missing body parts. Two entomologists (the lead author and a laboratory technologist experienced in Afrotropical Diptera) identified each specimen independently under a stereo-microscope using Afrotropical Dipteran morphological keys [20, 21]. We examined the arista, thoracic bristles, stripes, and wing venation, including the curvature of vein M₁, as well as abdominal colour and pattern. We identified *Chrysomya* species using a key to the Afrotropical members of the genus [22]. We separated *L. cuprina* from *L. sericata* by leg colour and hair counts [23, 24]. Unlike *L. sericata*, which has darker blue-black upper front legs, *L. cuprina* has brighter metallic-green upper front legs matching its body, and fewer hairs on the back of its head and shoulder behind the main bristle. We retained only specimens for which both entomologists agreed on genus and species.

### Image acquisition

We photographed each specimen once in dorsal view with the primary 12-megapixel camera (f/1.8) of a Samsung Galaxy S20 FE. The phone was fixed to a stand 8 cm above the specimen, which lay on a matt white ceramic tile. We kept focal distance and exposure constant and took all photographs between 10:00 and 15:00 to limit variation in daylight. We did not edit the images.

### Identification with iNaturalist and Gemini

We submitted the original image files individually to each tool from the same phone between 5 and 18 August 2026. Location metadata were left in the files. For iNaturalist (mobile application model), we recorded the first-ranked suggestion as the identification and noted all lower-ranked suggestions. For Gemini (Gemini 3.5 Flash-Lite mobile application model), we opened a new chat for each image and used the same prompt: “Identify this insect to the lowest taxonomic level possible. Report the genus and species (where possible). State your confidence (%) for each taxonomic level.”

### Outcome definitions

We classified each result as correct (genus and species matched the reference), partially correct (only the genus matched), incorrect (the genus did not match), or no result (no usable identification). Genus-level accuracy combined correct and partially correct results. Species-level accuracy included only correct results. We also classified each incorrect result by whether it fell within the correct family, in another fly family, in another insect order, or outside the insects. We treated Rhiniidae and Polleniidae as families separate from Calliphoridae; including them in Calliphoridae would not change any result, because no reference blowfly was assigned to either family.

### Statistical analysis

We calculated 95% confidence intervals for proportions with the Wilson method and compared the two tools on the same specimens with exact McNemar tests. To test whether the relative performance of the tools at genus level differed between *L. cuprina* and the other species, we compared the direction of discordant pairs between the two groups with Fisher’s exact test. We did not test the difference between genus-level and species-level accuracy within a tool, because a correct species is by definition also a correct genus.

To assess sensitivity to the reference identification, we rescored species-level accuracy after accepting either *L. cuprina* or *L. sericata* for the 65 *L. cuprina* specimens, and after treating all 65 as *L. sericata*. We measured how well Gemini confidence scores separated correct from wrong answers using the area under the receiver operating characteristic curve (AUC), with 95% confidence intervals from 5,000 bootstrap resamples. The species-level analysis included only specimens for which Gemini named a species. Analyses were performed in Python 3 with SciPy.

### Data availability

The specimen dataset and smartphone fly photographs are publicly available on Zenodo (https://doi.org/10.5281/zenodo.25453474).

## Results

To test the two AI tools in insect identification, we collected 156 adult calyptrate flies from abattoirs, refuse dumpsites, and residential areas in Awka. We excluded 37 damaged specimens. We (two entomologists) identified the 119 intact specimens using morphological keys and failed to agree on 19 (16%), which we also excluded. The remaining 100 specimens belonged to four species: *Lucilia cuprina* (n = 65), *Musca domestica* (n = 27), *Chrysomya megacephala* (n = 6), and *Sarcophaga africa* (n = 2) (Figure 1). As *L. cuprina* made up most of the sample, overall accuracy largely reflected performance on this one species. We therefore report results by species as well as overall.

**FIGURE 1:**
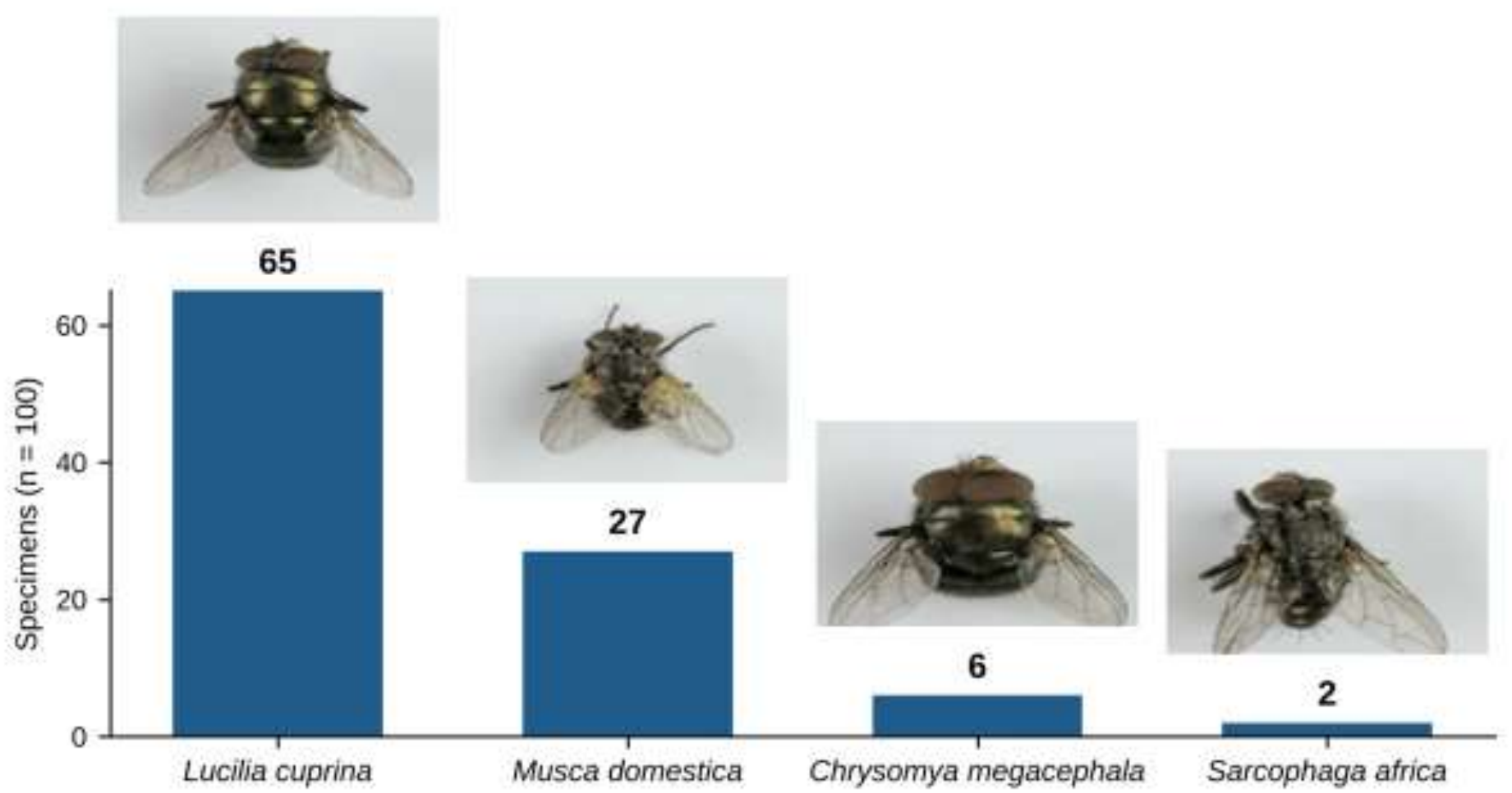
Species composition of the reference specimens. Number of specimens of each species identified by two-observer consensus (n = 100), with a representative dorsal photograph above each bar. Photographs are not to scale

### Neither tool reliably identified flies to species

Vector surveillance often requires species-level identification, so we first examined how often each tool returned the correct species. iNaturalist identified 24% of specimens correctly (95% CI 16.7-33.2%), compared with 9% for Gemini (95% CI 4.8-16.2%; exact McNemar P = 0.0007) (Figure 2a, 2c). The tools rarely agreed on the same specimen: both were correct for seven specimens, iNaturalist alone for 17, and Gemini alone for two. Both failed on the remaining 74 (Table 3).

**FIGURE 2:**
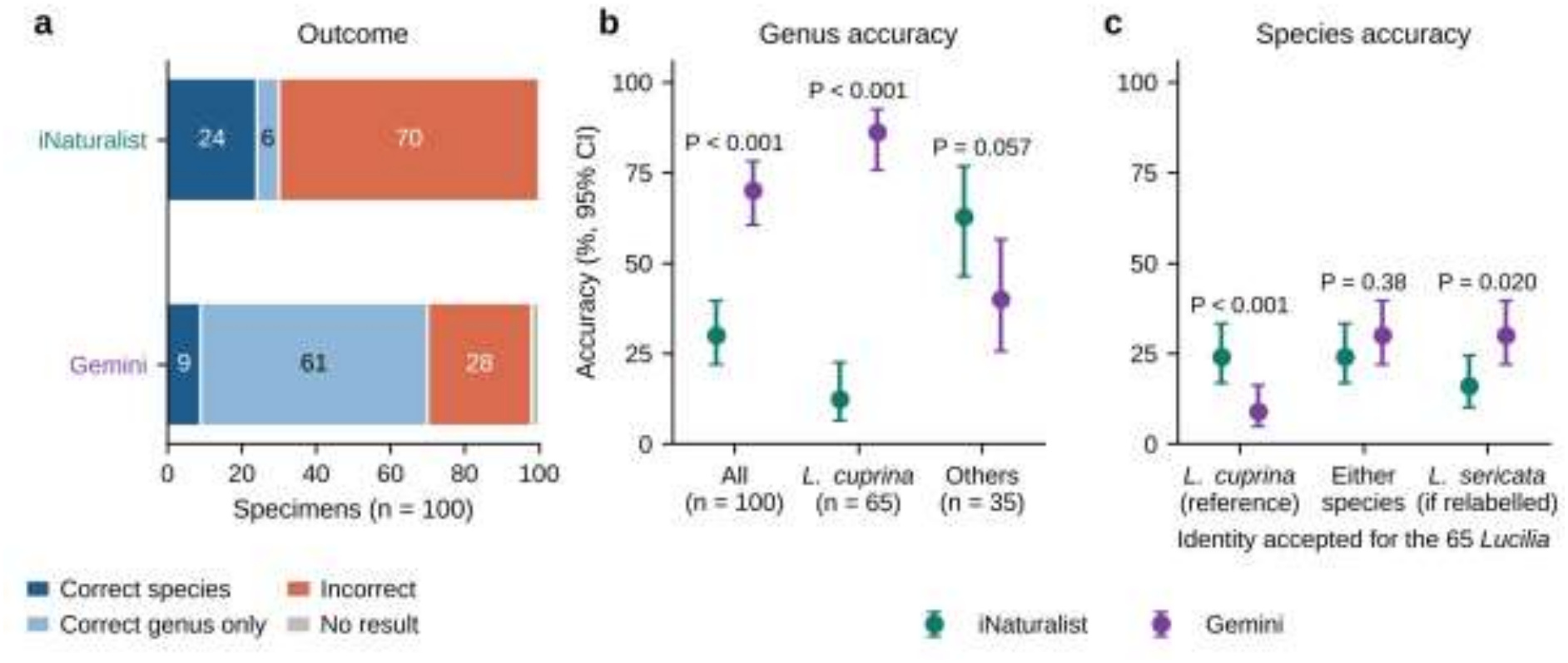
Identification accuracy of iNaturalist and Gemini. a) Outcome for each tool across 100 specimens. Gemini returned no result for two specimens. b) Genus-level accuracy across all specimens, for *L. cuprina*, and for the other three species combined. Points show accuracy, error bars show 95% Wilson confidence intervals, and P values are from exact McNemar tests. c) Species-level accuracy across all specimens when the 65 *L. cuprina* are scored against the reference identification, when either *L. cuprina* or *L. sericata* is accepted, and when they are treated as *L. sericata*.

The tools differed in how often they identified specimens to a species. iNaturalist named a species for 92 specimens, whereas Gemini did so for only 39 and otherwise stopped at genus or a higher level, or returned no result. When they did name a species, the two tools were correct at similar rates (24/92, 26% for iNaturalist; 9/39, 23% for Gemini). This suggests that iNaturalist performed better mainly because it named a species more often, not because its species names were more accurate.

Accuracy also varied among species (Table 1). iNaturalist performed better on *M. domestica* (12/27, 44%) than on *L. cuprina* (8/65, 12%). Gemini never returned *L. cuprina* or *S. africa* for any specimen. Both tools identified three of the six *C. megacephala* specimens, although this species and *S. africa* were too rare to support any conclusions. Overall, neither tool reached an accuracy high enough to support its use alone for species identification.

**TABLE 1:**
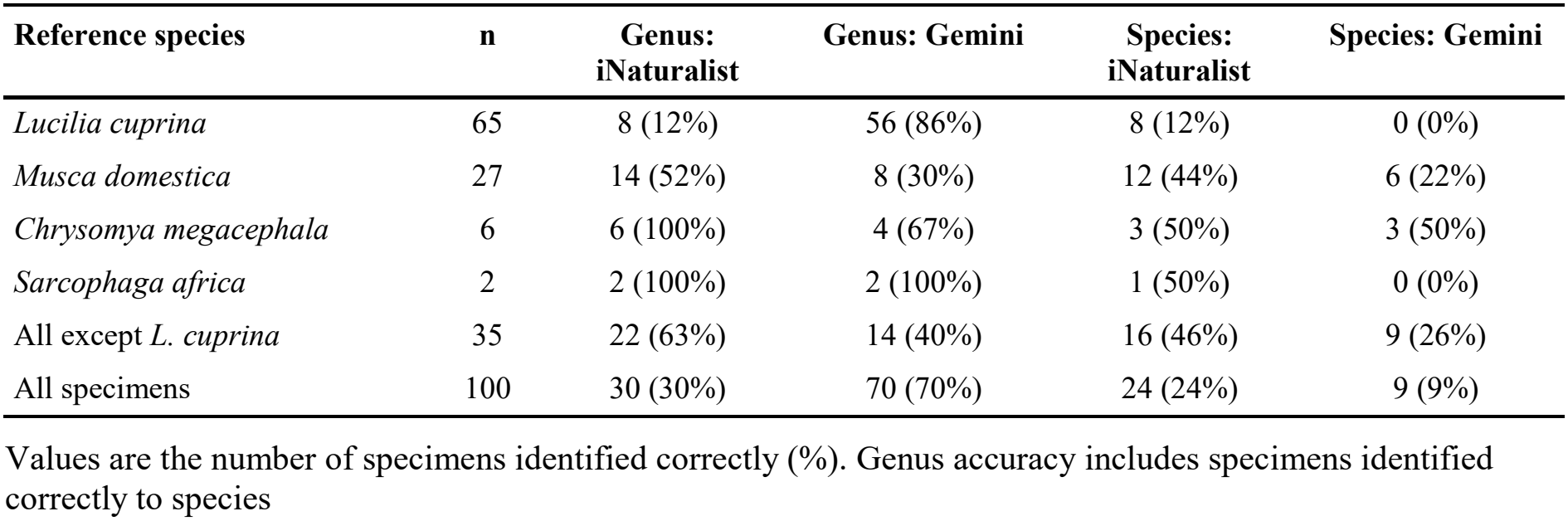
Identification accuracy by reference species.

| **Reference species** | **n** | **Genus: iNaturalist** | **Genus: Gemini** | **Species: iNaturalist** | **Species: Gemini** |
|---|---|---|---|---|---|
| *Lucilia cuprina* | 65 | 8 (12%) | 56 (86%) | 8 (12%) | 0 (0%) |
| *Musca domestica* | 27 | 14 (52%) | 8 (30%) | 12 (44%) | 6 (22%) |
| *Chrysomya megacephala* | 6 | 6 (100%) | 4 (67%) | 3 (50%) | 3 (50%) |
| *Sarcophaga africa* | 2 | 2 (100%) | 2 (100%) | 1 (50%) | 0 (0%) |
| All except *L. cuprina* | 35 | 22 (63%) | 14 (40%) | 16 (46%) | 9 (26%) |
| All specimens | 100 | 30 (30%) | 70 (70%) | 24 (24%) | 9 (9%) |

Values are the number of specimens identified correctly (%). Genus accuracy includes specimens identified correctly to species

**TABLE 2:** Sensitivity analyses and taxonomic error-level comparisons.

| **Comparison** | **iNaturalist** | **Gemini** | **Exact McNemar P** |
|---|---|---|---|
| Species-level accuracy (reference) | 24 (24%) | 9 (9%) | 0.0007 |
| Species-level accuracy (accept either *L. cuprina* or *L. sericata*) | 24 (24%) | 30 (30%) | 0.38 |
| Species-level accuracy (score *L. cuprina* as *L. sericata*) | 16 (16%) | 30 (30%) | 0.020 |
| Error outside the correct family | 16 (16%) | 20 (20%) | 0.48 |

Values are the number of specimens (% of 100 specimens)

### The species-level ranking depended on the identity of one blowfly

*L. cuprina* and *L. sericata* are difficult to separate by morphology [23, 24], and Gemini identified 21 of the 65 *L. cuprina* specimens as *L. sericata* (Figure 5). We therefore examined how far our species-level result depended on the reference identification of these flies. We rescored both tools under two alternatives: accepting either species as correct, and treating all 65 specimens as *L. sericata*.

The ranking of the tools changed (Figure 2c, Table 2). When we accepted either species, accuracy no longer differed between the tools (24% for iNaturalist versus 30% for Gemini; exact McNemar P = 0.38). When we treated the specimens as *L. sericata*, Gemini outperformed iNaturalist (30% versus 16%; P = 0.020). The higher species-level accuracy of iNaturalist therefore holds only if the reference identification of these 65 flies is correct. In contrast, the conclusion that neither tool is reliable remained unchanged in every case, as overall accuracy never exceeded 30% under any of these alternatives. Genus-level accuracy is unaffected by this choice.

### The genus-level advantage of Gemini came from a single species

Genus-level identification can still guide surveillance when species cannot be resolved. Across all specimens, Gemini recovered the correct genus more often than iNaturalist (70%, 95% CI 60.4-78.1% versus 30%, 95% CI 21.9-39.6%) (Figure 2b). Gemini alone was correct for 51 specimens and iNaturalist alone for 11 (exact McNemar P < 0.001). Of the 70 specimens that Gemini placed in the correct genus, it identified nine to the correct species, left 40 at genus, and assigned 21 to the wrong species.

However, this advantage was confined to *L. cuprina* (Figure 2b, Table 1). Gemini placed 56 of 65 *L. cuprina* specimens in the correct genus (86%), compared with eight for iNaturalist (12%; P < 0.001). Among the other 35 specimens, the direction reversed: iNaturalist recovered the correct genus for 22 (63%) and Gemini for 14 (40%), although this difference was not statistically significant (P = 0.057). The relative performance of the tools differed between *L. cuprina* and the other species (Fisher’s exact test on discordant pairs, P < 0.001). When we gave each species equal weight, mean genus-level accuracy was similar (66% for iNaturalist and 71% for Gemini), although two of the four species were represented by very few specimens.

A tool that answered “*Lucilia*” for every photograph would have scored 65% on this sample, close to the overall accuracy of Gemini. The overall genus-level result therefore reflects both the composition of our sample and the tools’ ability.

### Both tools placed flies in the wrong family at similar rates

A wrong answer within the correct family is less likely to mislead surveillance than one that places a fly in another family or order. We therefore examined how each incorrect identification fell from the reference species. iNaturalist placed 16 of 100 specimens outside the correct family, and Gemini placed 20 (exact McNemar P = 0.48) (Figure 3, Table 2). These errors made up a smaller share of the incorrect identifications by iNaturalist (16/70, 23%) than by Gemini (20/28, 71%), because iNaturalist made many more errors within the correct family.

**FIGURE 3:**
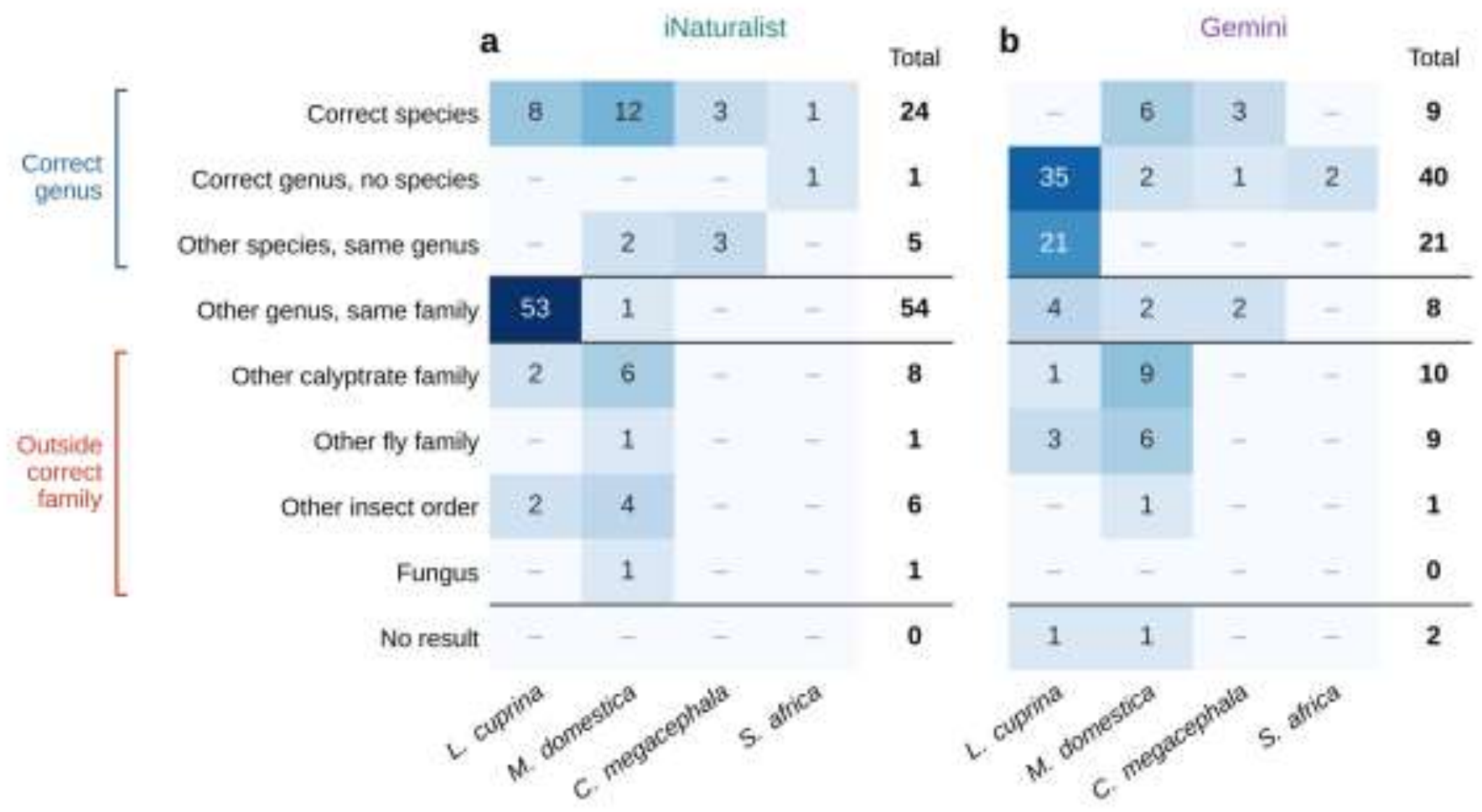
Taxonomic distance between each identification and the reference species. Number of specimens by outcome and reference species for a) iNaturalist and b) Gemini. Horizontal lines separate, from top to bottom, identifications in the correct genus, errors within the correct family, errors outside the correct family, and no result.

The within-family errors by iNaturalist were dominated by one confusion: it identified 42 of 65 *L. cuprina* specimens (65%) as *Chrysomya rufifacies*, another metallic green blowfly (Figure 5). Errors outside the correct family mostly involved *M. domestica*, which accounted for 12 of the 16 by iNaturalist and 16 of the 20 by Gemini. Gemini misplaced houseflies as blowflies, horseflies, and other flies. The most distant errors were more common with iNaturalist, which assigned six flies to bees or wasps and one to the insect-infecting fungus *Entomophthora muscae*. Gemini made one such error, identifying a housefly as a honeybee. Figure 5 lists every taxon returned. Since both tools made serious errors, we next asked whether their outputs could warn a user that an identification was wrong.

### The confidence stated by Gemini did not identify wrong identifications

We asked Gemini to state its confidence in each identification and tested whether this could separate correct from wrong answers. At genus level it could not do so reliably. Median confidence was 80% for the 70 correct genera and 70% for the 28 wrong ones, and the scores discriminated between them only weakly (area under the receiver operating characteristic curve (AUC) 0.61, 95% CI 0.46-0.75) (Figure 4a). Accepting only answers with a confidence of 80% or higher would have retained 53 specimens, of which 41 (77%) were correct, compared with 71% of all answers. High confidence was no safeguard: only four of the ten answers with a confidence of 90% or higher were correct. The housefly identified as a honeybee received 95%, the highest score in the dataset.

**FIGURE 4:**
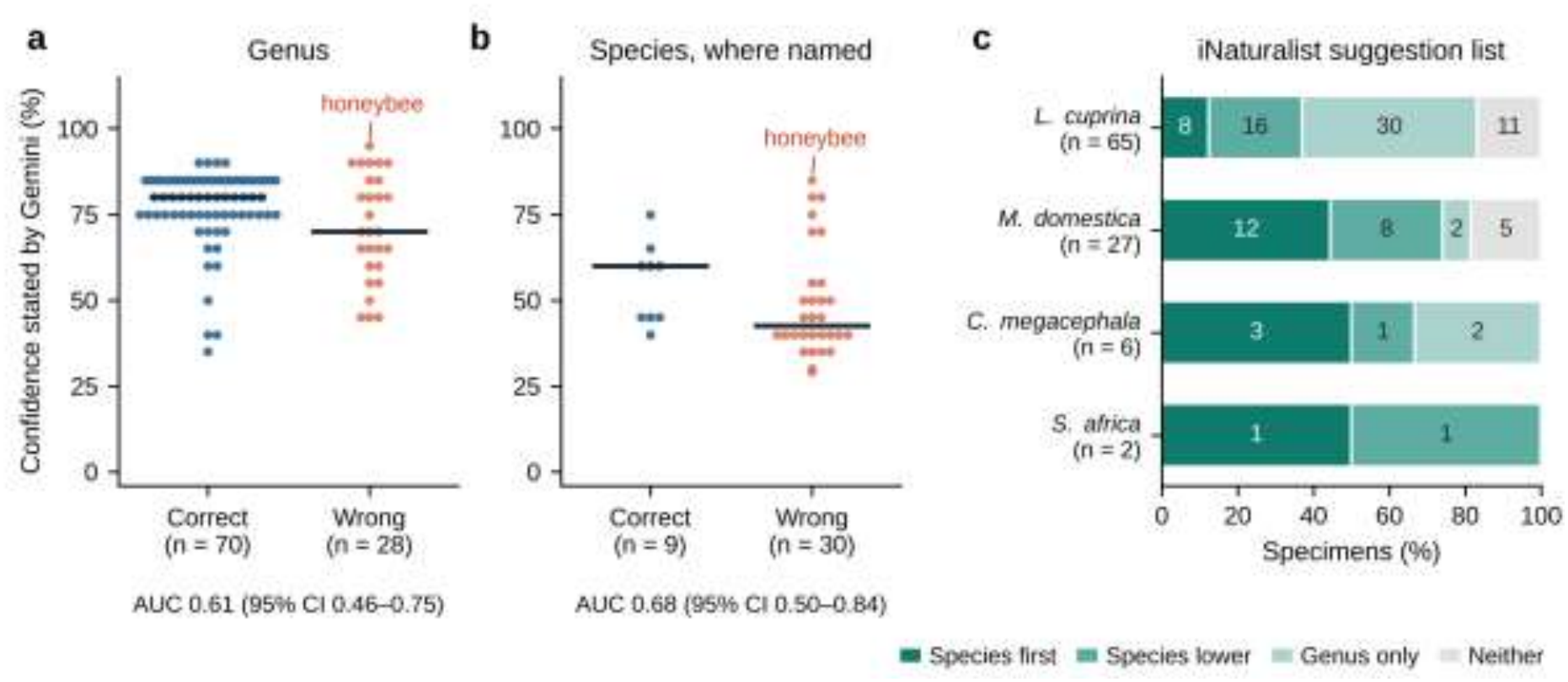
Information available to users for judging an identification. a) Confidence stated by Gemini at genus level for correct and wrong genera (n = 98; two specimens with no result are excluded). b) Confidence stated by Gemini at species level for the 39 specimens for which it named a species. Points are specimens and horizontal bars are medians. The housefly identified as a honeybee is labelled. AUC, area under the receiver operating characteristic curve. c) Position of the correct species or genus in the iNaturalist suggestion list, by reference species. Labels show specimen counts.

We then considered the 39 specimens for which Gemini named a species. Median species-level confidence was 60% for the nine correct names and 42.5% for the 30 wrong ones, again with weak discrimination (AUC 0.68, 95% CI 0.50-0.84) (Figure 4b). Of the seven names given with a confidence of 70% or higher, only one was correct. These findings indicate that users should not rely on the confidence stated by Gemini to decide which identifications to accept.

### The iNaturalist suggestion list and agreement between tools were more informative

iNaturalist returns a ranked list of four to five suggestions, of which we scored only the first. To test whether the rest of the list was informative, we recorded whether the correct species appeared anywhere in it. The correct species was ranked first for 24 specimens and lower for a further 26, so the list contained it for half of all specimens (Figure 4c). The list contained at least the correct genus for 84 specimens. The correct species appeared more often for *M. domestica* (20/27, 74%) than for *L. cuprina* (24/65, 37%).

Agreement between the tools was also informative, although it was uncommon. Both tools named the same genus for 22 specimens, and this genus was correct for 19 (86%). The three exceptions were all *L. cuprina* specimens that both tools placed in *Chrysomya*. Together, these results suggest that the suggestion list can narrow the candidates for a trained observer, and that disagreement between the tools can flag specimens for closer examination. The correct species was nevertheless missing from half of the lists, so the list cannot replace a taxonomic key.

## Discussion

We found that neither iNaturalist nor Gemini could reliably identify calyptrate flies from Awka to species using a single smartphone photograph. iNaturalist usually named a species and was usually wrong, whereas Gemini usually stopped at genus. Neither tool was consistently better. The genus-level advantage of Gemini was confined to *L. cuprina*, so a collection dominated by houseflies could have led to a different conclusion. Evaluations of these tools should therefore report accuracy for each species and, where possible, use balanced collections.

The most frequent errors involved flies that look alike from above. *L. cuprina* and *L. sericata* are separated mainly by small bristles and hairs on the thorax and head [24, 25], which a whole-body photograph does not resolve. Models trained on a limited set of fly species reach 91-94% accuracy, in some cases from wing images alone [26, 27], but they were tested only on species they were trained to recognise. Geographic bias in training data may also contribute. iNaturalist most often identified *L. cuprina* as *C. rufifacies*, an Asian and Australasian species absent from a recent key to African blowflies [25]. The confidence stated by Gemini offered no safeguard, consistent with a recent benchmark in which multimodal large language models did not reliably recognise when a bird could not be identified from an image [28].

Our study has several limitations. Most importantly, the reference identifications were based on morphology alone, and the species-level ranking of the tools reversed when we treated the *L. cuprina* specimens as *L. sericata*. Morphological identification of *L. cuprina* by an experienced observer was only 66% accurate in a study that checked it by sequencing [23]. *L. cuprina* was also rare in a DNA-barcoded survey of flies from southern Nigeria, in which *C. putoria* was common [5], whereas we recorded no *C. putoria*. Habitat, season, or trapping method could explain this difference, as could misidentification. The sample was small, came from one city, and included few *C. megacephala* and *S. africa*. We tested only intact specimens in a single dorsal view, so accuracy in routine field use is likely to be lower. iNaturalist could use the location stored in each photograph, whereas we gave Gemini no location in the prompt. We submitted each photograph once, and responses may vary between runs and versions. The analyses by species, of alternative reference identifications, and of agreement between tools were exploratory.

Despite these limitations, our results support a role for these tools as aids to expert identification. The iNaturalist suggestion list can shorten the search through a key, and disagreement between the tools can flag specimens for closer examination. Neither output should enter surveillance records without expert verification. Moving forward, we propose barcoding these specimens first, then building balanced, barcoded reference collections of West African flies with images that capture diagnostic structures.

## Conclusions

Smartphone-based AI platforms, including iNaturalist and Google Gemini, do not currently achieve the species-level accuracy required to replace trained entomologists in the public health surveillance of medically important calyptrate flies in Awka, Nigeria. Although iNaturalist’s ranked suggestion list provides potentially useful identification options, the presence of a plausible species among the suggested matches does not necessarily indicate that it is the correct identification. Similarly, platform-generated confidence scores should be interpreted cautiously, as they may not consistently reflect the accuracy of individual identifications. Differences in species representation and morphological similarity may also influence identification performance. Until locally validated, DNA-barcoded Afrotropical image datasets are established, public health and vector control programmes should treat smartphone AI outputs as preliminary identification aids, with expert verification remaining essential

## Appendices

**TABLE 3:**
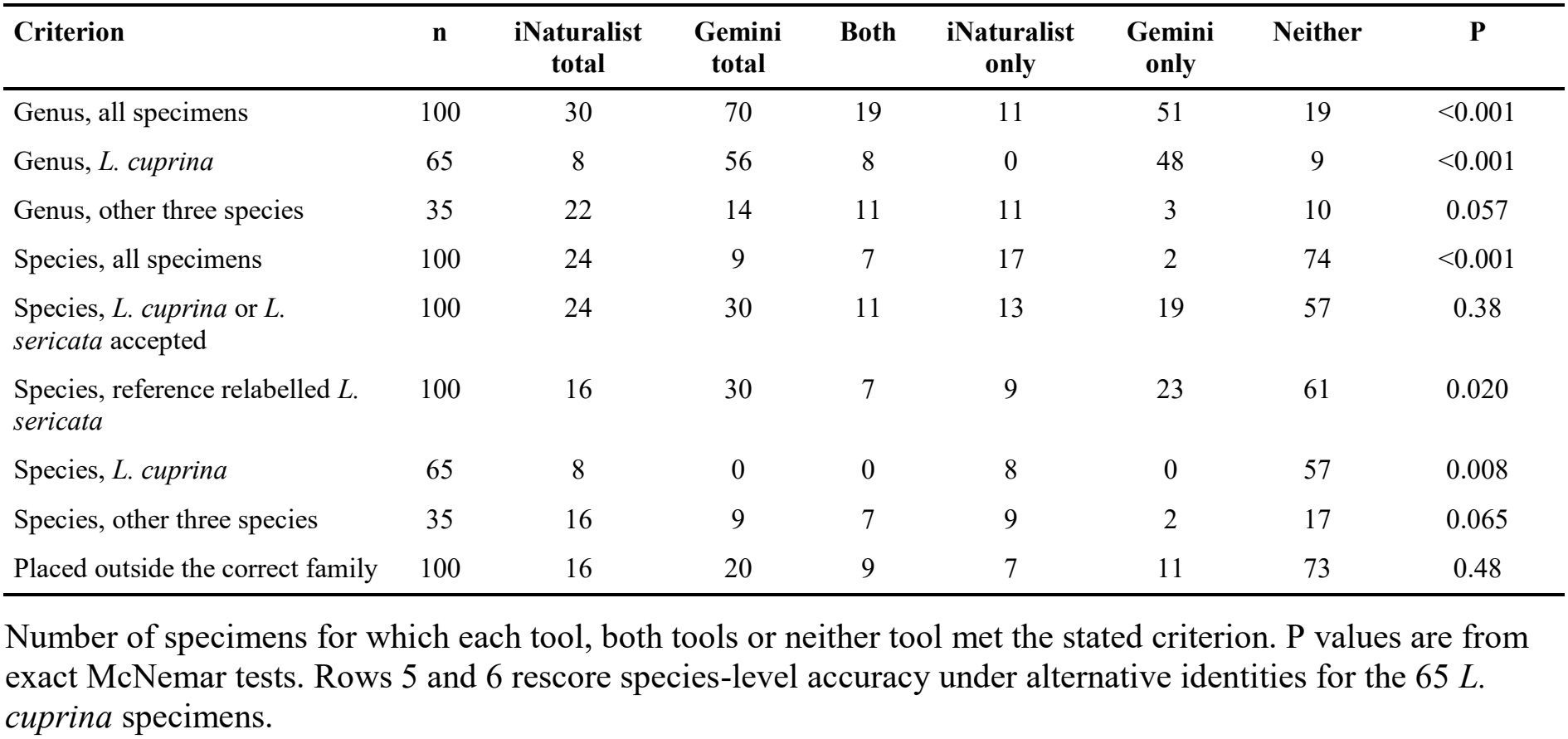
Paired comparison of the two tools.

**FIGURE 5:**
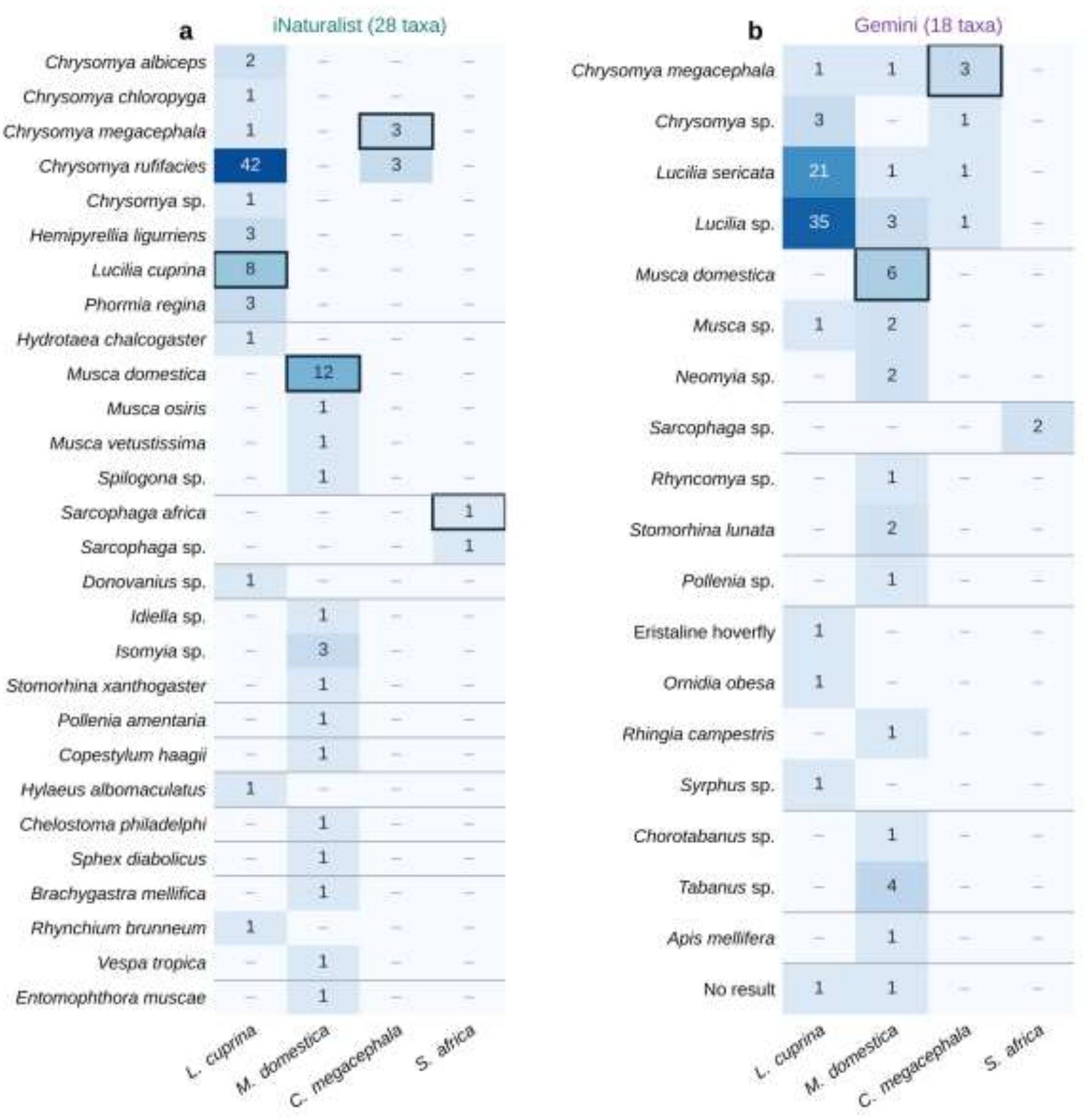
All taxa returned by each tool. Number of specimens assigned to each taxon by a) iNaturalist and b) Gemini, by reference species. Outlined cells are correct species-level identifications, horizontal lines separate families and dashes indicate zero. Gemini never returned *L. cuprina* or *S. africa*.

## Additional Information

### Author Contributions

All authors have reviewed the final version to be published and agreed to be accountable for all aspects of the work.

**Concept and design:** Maduabuchi I. Aniekwe

**Acquisition, analysis, or interpretation of data:** Maduabuchi I. Aniekwe, Chukwuemeka C. Ofordile, Ifeanyi F. Omah, Emmanuel O. Ogbuefi

**Drafting of the manuscript:** Maduabuchi I. Aniekwe, Emmanuel O. Ogbuefi

**Critical review of the manuscript for important intellectual content:** Maduabuchi I. Aniekwe, Chukwuemeka C. Ofordile, Ifeanyi F. Omah, Emmanuel O. Ogbuefi

**Supervision:** Maduabuchi I. Aniekwe

## Acknowledgements

We thank Mr. Benjamin Umeanor, departmental laboratory technician, for his assistance with microscopy and morphological identification.

## References

1. Kutty SN, Pape T, Wiegmann BM, Meier R: Molecular phylogeny of the Calyptratae (Diptera: Cyclorrhapha) with an emphasis on the superfamily Oestroidea and the position of Mystacinobiidae and McAlpine’s fly. Systematic Entomology. 2010, 35:614–635. 10.1111/j.1365-3113.2010.00536.x

2. Graczyk TK, Knight R, Tamang L: The role of non-biting flies in the epidemiology of human infectious diseases. Microbes and infection. 2001, 3:231–235. 10.1016/S1286-4579(01)01371-5

3. Ugbogu OC, Nwachukwu NC, Ogbuagu UN: Isolation of *Salmonella* and *Shigella* species from house flies (*Musca domestica* L.) in Uturu, Nigeria. African Journal of Biotechnology. 2006, 5:1090–1091. 10.5897/AJB06.080

4. Odetoyin B, Adeola B, Olaniran O: Frequency and antimicrobial resistance patterns of bacterial species isolated from the body surface of the housefly (*Musca domestica*) in Akure, Ondo State, Nigeria. Journal of Arthropod-Borne Diseases. 2020, 14:88–96. 10.18502/jad.v14i1.2715

5. Onwugamba FC, Mellmann A, Nwaugo VO, Süselbeck B, Schaumburg F: Antimicrobial resistant and enteropathogenic bacteria in ‘filth flies’: a cross-sectional study from Nigeria. Scientific Reports. 2020, 10:16990. 10.1038/s41598-020-74112-x

6. Deakpe TE, Manyi MM, Utume LN: Pathogenic parasites and bacteria associated with the housefly (*Musca domestica*) in Makurdi; a fly-infested area in central Nigeria. Nigerian Journal of Parasitology. 2018, 39:24–30.

7. Otu-Bassey IB, Efretuei GK, Mbah M: Gut parasites of medical importance harboured by *Musca domestica* in Calabar, Nigeria. Tropical Parasitology. 2022, 12:99–104. 10.4103/tp.tp_51_21

8. Jallow BJJ, Gassara G, Bajinka O, et al.: Human myiasis in Sub-Saharan Africa: a systematic review. PLoS Neglected Tropical Diseases. 2024, 18:e0012027. 10.1371/journal.pntd.0012027

9. Geden CJ, Nayduch D, Scott JG, et al.: House fly (Diptera: Muscidae): biology, pest status, current management prospects, and research needs. Journal of Integrated Pest Management. 2021, 12:39. 10.1093/jipm/pmaa021

10. Calvignac-Spencer S, Merkel K, Kutzner N, et al.: Carrion fly-derived DNA as a tool for comprehensive and cost-effective assessment of mammalian biodiversity. Molecular ecology. 2013, 22:915–924. 10.1111/mec.12183

11. Phetla V, Mwale M, Thekisoe O, Monyama MC: Understanding the distribution of Muscidae flies and their role as vectors of bacterial pathogens in South Africa: a review using BOLD barcoding data. Veterinary Medicine and Science. 2026, 12:e70934. 10.1002/vms3.70934

12. Batovska J, Cogan NOI, Blacket MJ, Cunningham JP: Prospects and challenges of implementing DNA metabarcoding for high-throughput insect surveillance. GigaScience. 2019, 8:giz092. 10.1093/gigascience/giz092

13. Sontigun N, Sukontason KL, Zajac BK, et al.: Wing morphometrics as a tool in species identification of forensically important blow flies of Thailand. Parasites & vectors. 2017, 10:229. 10.1186/s13071-017-2163-z

14. Liu M, Clarke LJ, Baker SC, Jordan GJ, Burridge CP: A practical guide to DNA metabarcoding for entomological ecologists. Ecological entomology. 2020, 45:373–385. 10.1111/een.12831

15. Valentini A, Pompanon F, Taberlet P: DNA barcoding for ecologists. Trends in ecology & evolution. 2009, 24:110–117. 10.1016/j.tree.2008.09.011

16. Sheard JK, Adriaens T, Bowler DE, et al.: Emerging technologies in citizen science and potential for insect monitoring. Philosophical Transactions of the Royal Society of London. Series B: Biological Sciences. 2024, 379:20230106. 10.1098/rstb.2023.0106

17. Truong MXA, van der Wal R: Exploring the landscape of automated species identification apps: development, promise, and user appraisal. BioScience. 2024, 74:601–613. 10.1093/biosci/biae077

18. Gemini Team, Georgiev P, Lei VI, et al.: Gemini 1.5: unlocking multimodal understanding across millions of tokens of context. arXiv. 2024, 10.48550/arXiv.2403.05530

19. Gibb TJ, Oseto C: Insect Collection and Identification: Techniques for the Field and Laboratory. Academic Press, London:2019. 10.1016/C2018-0-00136-X

20. Kirk-Spriggs AH, Sinclair BJ: Manual of Afrotropical Diptera. Kirk-Spriggs AH, Sinclair BJ (ed): South African National Biodiversity Institute, South Africa; 2017.

21. Service MW: Medical Entomology for Students. Cambridge University Press, Cambridge; 2012. 10.1017/CBO9781139002967

22. Irish S, Lindsay T, Wyatt N: Key to adults of Afrotropical species of the genus *Chrysomya* Robineau-Desvoidy (Diptera: Calliphoridae). African Entomology. 2014, 22:297–306. 10.4001/003.022.0210

23. Brett PTJ, Lawrence KE, Kenyon PR, Gedye K, Fermin LM, Pomroy W: An assessment of the accuracy of morphological techniques for identifying *Lucilia cuprina* and *Lucilia sericata* (Diptera: Calliphoridae). New Zealand Veterinary Journal. 2025, 10.1080/00480169.2025.2566927

24. Williams KA, Villet MH: Morphological identification of *Lucilia sericata*, *Lucilia cuprina* and their hybrids (Diptera, Calliphoridae). Zookeys. 2014, 420:69–85. 10.3897/zookeys.420.7645

25. Lutz L, Williams KA, Villet MH, Ekanem M, Szpila K: Species identification of adult African blowflies (Diptera: Calliphoridae) of forensic importance. International journal of legal medicine. 2018, 132:831–842. 10.1007/s00414-017-1654-y

26. Ling MH, Ivorra T, Heo CC, et al.: Machine learning analysis of wing venation patterns accurately identifies Sarcophagidae, Calliphoridae and Muscidae fly species. Medical and Veterinary Entomology. 2023, 37:767–781. 10.1111/mve.12682

27. Ma Y, Niu L, Wang B, et al.: Preliminary development of Global-Local Balanced Vision Transformer deep learning with DNA barcoding for automated identification and validation of forensic sarcosaphagous flies. Insects. 2025, 16:529. 10.3390/insects16050529

28. Lawrence L, Chasmai M, Daroya R, et al.: RealBirdID: benchmarking bird species identification in the era of MLLMs. arXiv, 2026. 10.48550/arXiv.2603.27033

